# Magnetic Thermosensitive Liposomes as a Multifunctional Platform for the Controlled Delivery of siRNA to Schwann Cells

**DOI:** 10.64898/2026.12.04.771295

**Authors:** Zied Ferjaoui, Tatiana El Jalkh, Bouchra Sidi Yakoub, Damien Le Menuet, Yun Luo, Halima Alem, Hugo Salmon, Sophie Bernard

**Affiliations:** Université Paris Cité, INSERM, Health & Functional Exposomics - HealthFex, F-75006 Paris, France; Université Paris Cité, LCBPT, CNRS, F-75006 Paris, France; Université de Lorraine, IJL, CNRS, F-54000 Nancy, France; Université Paris Cité, NABI Nanomédecine, Biologie Extracellulaire, Intégratome et Innovations, CNRS UMR8175, INSERM U1334, F-75006 Paris, France

**Keywords:** Fe_3-δ_O_4_ NPs, magnetic thermosensitive liposomes, responsive nanomaterials, PEG, siRNA, drug delivery, MSC 80 cell line, Schwann cells, Hsp70

## Abstract

The development of efficient delivery systems for small interfering RNA (siRNA) represents an important step toward the advancement of RNA-based therapeutics. However, the challenges related to the stability of siRNAs, their intracellular delivery, and the control of their release remain significant obstacles, particularly in the context of targeting hard-to-reach tissues such as the nervous system.

In this study, we developed magnetic thermosensitive liposomes (MTSL+PEG) composed of 1,2-dipalmitoyl-sn-glycero-3-phosphatidylcholine (DPPC), cholesterol, and DSPE-PEG_2000_ and loaded with Fe_3-δ_O_4_ nanoparticles (NPs) and a fluorescent model siRNA. These nanocarriers combine the magnetic properties of Fe_3-δ_O_4_ NPs with the thermosensitive properties of the liposomal membrane. The fluorescent model siRNA was used as a proof-of-concept cargo to evaluate siRNA encapsulation, temperature-dependent release, and cellular uptake. Physicochemical characterization demonstrated superparamagnetic behavior, with a saturation magnetization of approximately 24 emu.g^−1^ for the MTSL+PEG formulation, and an siRNA encapsulation efficiency of approximately 72%. MTSL+PEG showed limited siRNA release at 37 °C, whereas exposure to 41 °C resulted in progressive siRNA release, reaching approximately 100% after 60 h in both serum-free and 50% FBS-containing media. Cytotoxicity assays using the MSC 80 mouse Schwann cell line showed no marked reduction in cell viability at concentrations up to 100 µg.mL^−1^. Raman spectroscopy and confocal microscopy provided evidence of cellular uptake of MTSL+PEG-associated material in MSC 80 cells. Furthermore, exposure of MSC 80 cells to 41 °C was associated with increased *Hspa1a* mRNA and Hsp70 protein expression compared with the 37 °C condition.

Overall, these results support the feasibility of MTSL+PEG nanocarrier combining magnetic functionality and temperature-responsive delivery of a model siRNA in Schwann cells. This proof-of-concept study provides a basis for further development of magnetic thermosensitive liposomal systems for controlled intracellular siRNA delivery and externally triggered thermal stimulation.

**Graphical Abstract:** This work describes the preparation of thermosensitive magnetic liposomes and their use for the delivery of a model siRNA to Schwann cells. Fe_3-δ_O_4_ nanoparticles provide magnetic responsiveness, while the DPPC-based membrane enables temperature-responsive release of siRNA at 41°C. These nanovectors showed efficient cellular uptake, low cytotoxicity, and activation of the heat-shock response, thereby highlighting their potential as a platform for controlled intracellular delivery.

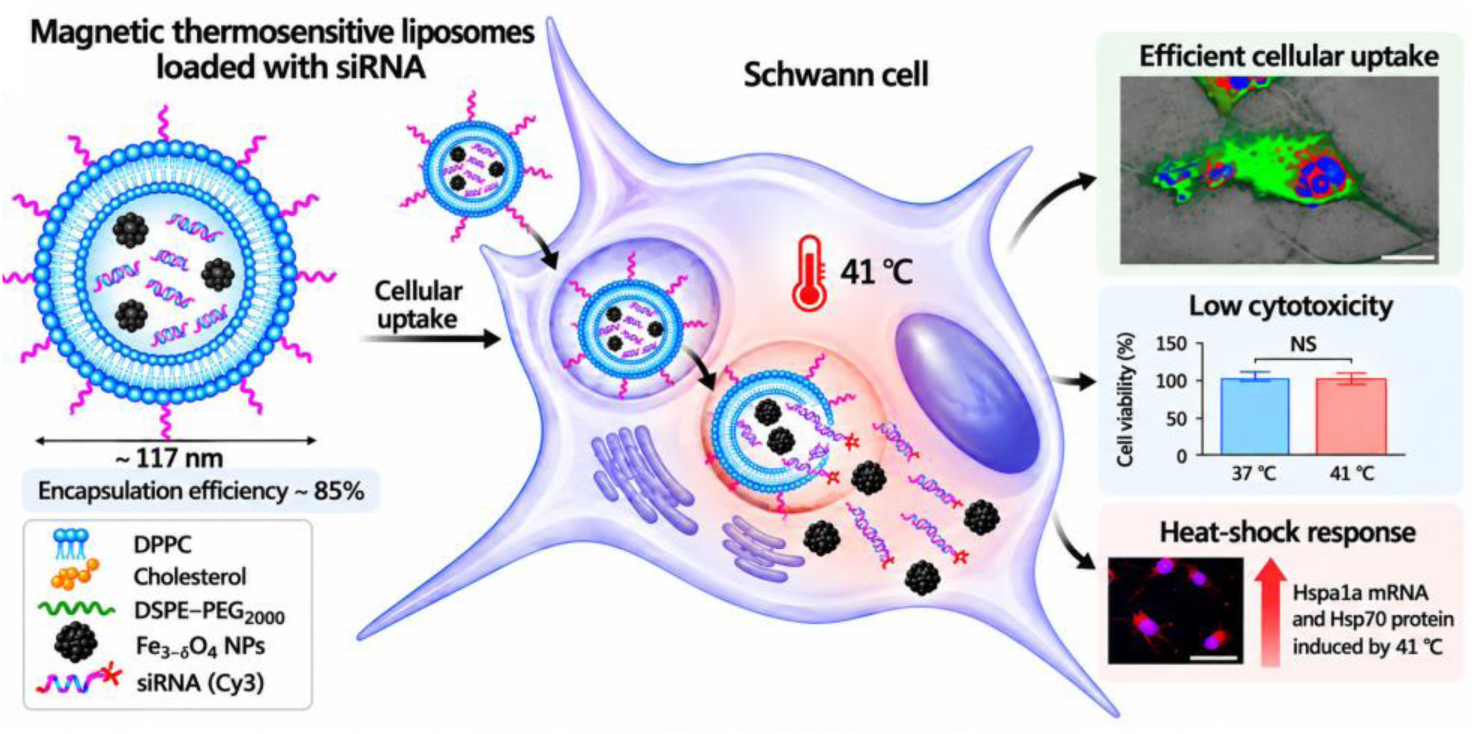

## 1. INTRODUCTION

Lipid-based nanoparticles have emerged as one of the most advanced platforms for the delivery of therapeutic nucleic acids^1,2^. Initially developed for the delivery of plasmid DNA and small interfering RNA (siRNA), these systems have gained considerable attention following their successful development for the delivery of mRNA vaccine during the COVID-19 pandemic^3^. Beyond vaccination, lipid-based nanocarriers have shown considerable potential for the delivery of nucleic acid therapeutics, notably siRNA, particularly in the context of diseases requiring targeted and controlled gene modulation^4^. However, the precise spatiotemporal control of the delivery and release of nucleic acids remains challenging, especially in tissues that are difficult to access such as those of the nervous system^5^. In addition, the limited stability of naked siRNAs, their susceptibility to degradation and their poor pharmacokinetic properties require the use of appropriate delivery systems to protect the nucleic acids and facilitate their intracellular transport^6,7^.

The peripheral nervous system (PNS) comprises all nerves occurring outside of the central nervous system^8^. Schwann cells (SCs) are the primary glial cells of the PNS, they cover most of the axon surface area and are essential to maintaining the proper function of nerves, in particular myelination, axonal metabolic support, protection, and regeneration. As SCs play a direct role in the maintenance and regeneration of peripheral nerves, they represent a key cellular target for therapeutic strategies aimed at treating peripheral neuropathies^9^. Among inherited peripheral neuropathies, Charcot–Marie–Tooth disease type 1A (CMT1A) is the most common one, with an estimated prevalence of approximately 1 in 4,000 individuals^10^. The disease is characterized by progressive peripheral nerve dysfunction, resulting in muscle weakness, sensory abnormalities, and impaired motor function. CMT1A is primarily caused by a duplication of the genomic region containing the *PMP22* gene which codes for the peripheral myelin protein 22^11^, a major component of the peripheral myelin. Its altered expression disrupts Schwann cell homeostasis and contributes to abnormal myelin formation and progressive axonal dysfunction^12^. Despite extensive research, there are currently no FDA approved therapies specifically targeting the molecular cause of CMT1A. Current treatment therefore mainly relies on symptomatic management and supportive approaches.

PMP22 is a hydrophobic transmembrane protein whose folding and degradation is tightly regulated within Schwann cells^13^. In CMT1A, PMP22 overexpression can overload cellular protein-folding and degradation pathways, promoting the accumulation of misfolded and aggregated PMP22^14^. The clearance of misfolded proteins involves several intracellular quality-control mechanisms, including the ubiquitin-proteasome system and the autophagy–lysosomal pathway. In addition, heat-shock proteins (HSPs), particularly Hsp70, act as molecular chaperones that participate in protein folding and the cellular response to proteotoxic stress^15^. These mechanisms have therefore attracted interest as potential therapeutic targets for reducing PMP22-associated cellular dysfunction^16^. Several therapeutic strategies have been investigated for CMT1A, including approaches aimed at modulating PMP22 expression or enhancing the cellular mechanisms responsible for the clearance of misfolded proteins^15,17^.

Among these approaches, RNA interference is a promising strategy for reducing the expression of disease-associated proteins at the post-transcriptional level. Boutary *et al.*^18^ reported that squalene-based siRNA nanoparticles targeting PMP22 reduced PMP22 expression and promoted the regeneration of myelinated axons in CMT1A mouse models, highlighting the therapeutic potential of siRNA-mediated PMP22 silencing. However, efficient delivery of siRNA to Schwann cells remains a major challenge. The physicochemical properties of the nanocarrier, including lipid composition, particle size, surface charge, and the presence of targeting or stabilizing components, can influence cellular interactions and intracellular delivery. In this context, Lee *et al.* ^19^ demonstrated that the composition of liposomes can affect their uptake by Schwann cells, with formulations containing cholesterol showing enhanced cellular uptake. These findings emphasize the importance of optimizing the composition of lipid-based carriers for efficient delivery to Schwann cells.

Magnetic nanoparticles can also be incorporated into lipid-based nanocarriers to provide additional functionality and enable external control of their behavior. Béalle *et al.* ^20^ developed magnetic liposomes composed of 1,2-distearoyl-sn-glycero-3-phosphocholine (DSPC) and 1,2-distearoyl-sn-glycero-3-phosphoethanolamine-N-[methoxy(polyethyleneglycol)-2000](DSPE-PEG2000) containing γ-Fe_2_O_3_ nanoparticles, demonstrating their potential for magnetically guided biomedical applications. The incorporation of superparamagnetic iron oxide nanoparticles into liposomal systems can confer magnetic responsiveness and, under an appropriate alternating magnetic field (AMF), enable magnetically-induced local heating. Combining magnetic nanoparticles with thermosensitive liposomes therefore offers the possibility of developing multifunctional nanocarriers in which an external stimulus can be used to modulate membrane properties and cargo release.

Thermosensitive liposomes are designed by adjusting their lipid composition to promote increased membrane permeability and cargo release within a defined temperature range. In the present study, the liposomal formulation was composed of 1,2-dipalmitoyl-sn-glycero-3-phosphatidylcholine (DPPC), cholesterol, and DSPE-PEG_2000_. DPPC has a main phase transition temperature (Tm) of approximately 41 °C^21^, making it suitable for a thermosensitive formulation responsive to mild hyperthermia. Around this temperature, changes in membrane organization can increase lipid membrane permeability and promote cargo release. Cholesterol was added to modulate membrane stability^19^, while DSPE-PEG_2000_ was included to improve colloidal stability and reduce nonspecific interactions^19^. Fe_3−δ_O_4_ magnetic iron oxide nanoparticles (NPs) were incorporated to provide magnetic functionality^22,23^. The combination of magnetic nanoparticles and thermosensitive liposomes therefore offers a multifunctional platform for combining magnetic responsiveness with temperature-dependent cargo release.

In this proof-of-concept study, we developed magnetic thermosensitive liposomes containing Fe_3−δ_O_4_ NPs and a fluorescent model siRNA. The model siRNA was used to evaluate encapsulation, temperature-dependent release, and cellular uptake in a mouse Schwann cell line (MSC 80). The formulation was characterized in terms of its physicochemical, magnetic, stability, and biological properties. Finally, the cellular Hsp70 response to mild hyperthermia was investigated following exposure to 41 °C using external heating. Overall, this study provides a first step toward the development of a multifunctional thermoresponsive platform for controlled siRNA delivery to Schwann cells.

## 2. MATERIALS AND METHODS

### 2.1. Materials

1,2-dipalmitoyl-sn-glycero-3-phosphatidylcholine (DPPC); MISSION siRNA Fluorescent Universal Negative Control #1, Cyanine 3 (siRNA) (SIC003); Dulbecco’s modified Eagle medium – high glucose (DMEM); phosphate-buffered saline (PBS); fetal bovine serum (FBS); 100 U.mL^−1^ penicillin/streptomycin; GlutaMAX supplement; iron(III) chloride hexahydrate (98%); iron(II) sulfate heptahydrate (99.5%); ammonia solution (NH_3_, 28−30% w/v) and sodium citrate (99.8%) were obtained from Sigma-Aldrich (St. Louis, MO, USA). Cholesterol (Chol); 1,2-distearoyl-sn-glycero-3-phosphoethanolamine-N-[amino(polyethylene glycol)-2000] (DSPE-PEG_2000_); 1-oleoyl-2-{6-[(7-nitro-2-1,3-benzoxadiazol-4-yl)amino]hexanoyl}-sn-glycero-3-phosphate (NBD PA) and 1,2-dioleoyl-sn-glycero-3-phosphoethanolamine-N-(lissamine rhodamine B sulfonyl) (Liss Rhod PE) were purchased from Avanti Polar Lipids (Alabaster, AL, USA)._Dimethyl sulfoxide (DMSO, 99%) and secondary antibodies for Western blot goat anti-mouse DyLight 800 (SA5-35521), goat anti-rabbit DyLight 680 (35568) were from Thermo Fisher Scientific (Waltham, MA, USA). Anti-hsp70 mouse monoclonal antibody (ab2787) and anti-beta actin rabbit polyclonal antibody (ab8227) were from Abcam (Cambridge, UK).

### 2.2. **Synthesis of Fe_3-δ_**O**_4_** N**Ps**

The superparamagnetic nanocrystals were synthesized by coprecipitation^24,25,26,27^. A mixture of FeCl_3_ 6H_2_O (6 mmol; 1.622 g) and FeSO_4_ 7H_2_O (5 mmol; 1.39 g) was dissolved in 40 mL water in a three-necked round-bottom flask. Subsequently, 5 mL of a 28% (v/v) aqueous ammonia solution were included in the mix and the final solution was heated at 90°C under an argon atmosphere with magnetic stirring. Then, 4.4 g (14.9 mmol) of sodium citrate in 15 mL of water were added drop by drop until a black solution was obtained. The reaction mixture was further stirred. Fe_3-δ_O_4_ NPs were finally recovered by magnetic separation, washed several times with ethanol, and dispersed again in 100 mL of water.

### 2.3. Preparation of liposomes

The extrusion method was used to produce thermosensitive liposomes (TSLs) with or without PEG, loaded with siRNA and Fe_3−δ_O_4_ NPs. Briefly, the phospholipid mixture (DPPC/Chol [90/10 mol%] or DPPC/Chol/DSPE-PEG2000 [85/10/5 mol%]) and 0.5% NBD PA were both dissolved in 1 mL of chloroform and transferred into a glass tube for 10 min under a gentle stream of argon to remove any trace of the organic solvent. The dried lipid film was hydrated with 1 mL of PBS containing 250 µg.mL^−1^ of magnetic NPs for the preparation of TSLs+PEG. For siRNA-loaded MTSL+PEG, the dried lipid film was hydrated with 1 mL of a suspension of Fe_3−δ_O_4_ NPs (250 µg.mL^−1^) in PBS containing 2 µM siRNA, allowing the siRNA and magnetic NPs to be co-encapsulated during liposome formation.

In order to reduce and homogenize the size of TSLs, the suspensions were extruded 10 times through a 100 nm polycarbonate membrane at 60 °C, above the DPPC main phase transition temperature, using an Avanti Mini-Extruder (Avanti Polar Lipids, Alabaster, AL, USA).

The MTSLs+PEG (magnetic thermosensitive liposome with PEG) samples were purified from unencapsulated Fe_3−δ_O_4_ NPs and siRNA by centrifugation (20,000 × g, 4 °C, 1 h) and magnetic-activated sorting (2 h, three times) ^28^. The resulting samples were then stored at 4 °C until further experiments.

### 2.4. Characterization of Fe_3-δ_O_4_ NPs and MTSLs+PEG

The Fe_3-δ_O_4_ NPs and MTSLs+PEG samples were prepared in PBS and observed using transmission electron microscopy (TEM). TEM (JEM-ARM200F with a cold FEG, TEM/STEM equipped with a probe-forming spherical aberration (Cs) and image correctors) was performed at an accelerating voltage of 200 kV.

Raman spectroscopy-based (Jobin-Yvon LabRam HR800 microspectrometer) measurements of Fe_3-δ_O_4_ NPs and MTSLs+PEG were performed using an excitation wavelength of 638 nm from a He-Ne laser with a 5 mW power at the sample surface. Spectra were recorded between 200 cm^−1^ and 3,000 cm^−1^ with a resolution of 1 cm^−1^, the acquisition time for each spectrum was 3 s. The properties of the Fe_3-δ_O_4_ NPs and magnetoliposomes were investigated by a superconducting quantum interference device combined with a vibrating sample magnetometer (SQUID-VSM).

Dynamic light scattering (DLS) and nanoparticle tracking analysis (NTA) were performed at room temperature using a Zetasizer Nano ZS instrument (Malvern Instruments, Southborough, MA, USA) with a He-Ne laser (4 mW, 633 nm) in order to determine the hydrodynamic diameter (HD) of the particles, polydispersity index (PDI) and zeta potential (ZP) of Ls and siRNA-loaded with MTSLs or MTSLs+PEG.

### 2.5. Stability of MTSLs+PEG

The MTSLs+PEG samples were stored at 4°C and their stability was determined by DLS in PBS up to 60 days by measuring the HD, PDI and ZP. Each measurement was carried out in triplicate, and a mean value was obtained.

### 2.6. Quantification of siRNA Released from MTSLs+PEG

The release of siRNA from MTSLs+PEG was quantified using a NanoDrop UV–Vis spectrophotometer. The sample was centrifuged (20,000 g, 10 min), and the supernatant was measured by UV-Vis spectroscopy. The concentration was based on a calibration curve prepared for siRNA at 260 nm. The level of siRNA release as a function of time (at 37°C and 41°C) was determined from free siRNAs remaining in solution. The drug-loading efficiency (DLE), and percentage of drug released (%) could then be calculated from equations 1−2.

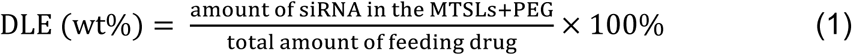

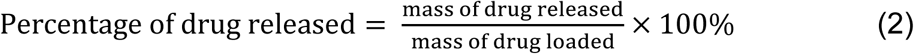

### 2.7. Formation of a Protein Corona

The MTSLs+PEG samples were diluted in DMEM containing 0%, 10% and 50% FBS. Under constant agitation, the dispersion was done for 0 h, 2 h, 5 h, 24 h, 48 h and 72 h at 37°C. The separation of MTSLs+PEG with a protein corona was carried out by centrifugation at 20,000 g, at 4°C, for 1 h^27^. The resulting pellet, consisting of MTSLs+PEG with adsorbed molecules, was suspended in 1 mL of PBS and subsequently washed through three centrifugation steps at 20,000 g and at 4°C for 1 h. After the last step, the sample was suspended again in 1 mL of PBS. To study the presence of a protein corona, particle size and zeta potential were measured by DLS.

### 2.8. Biological Characterization

#### Cell Culture

The mouse Schwann cell line 80 (MSC 80) was grown in Dulbecco’s modified Eagle medium (DMEM) supplemented with GlutaMAX (Life Technologies, Carlsbad, CA, USA), 10% (vol/vol) fetal bovine serum FBS and 1X GlutaMAX (Invitrogen) and Antibiotic-Antimycotic 1X (Invitrogen) at 37°C in a 5% CO_2_ atmosphere.

#### Cell Treatment

The cells were seeded for 24 hours into a 96-well plate at a density of 2.5 x10^4^ per well. They were then exposed to MTSLs+PEG (range 2.5−150 μg.mL^−1^), for 24 h, 48 h and 72 h, at 37°C or 5 h at 41°C.

#### MTT Assay

Cell viability was assessed by the MTT [3-(4,5-dimethylthiazol-2-yl)-2,5-diphenyl-2H-tetrazolium bromide; Sigma-Aldrich] colorimetric assay, which determines the ability of mitochondrial dehydrogenase in cells to reduce MTT to purple-colored formazan crystals. Following incubation, they were washed twice with cold PBS, fresh medium was added, and they were then maintained in an incubator. After 24 h, the medium was removed, the MTT solution was included to each well, and the cells were incubated for 3 h. The formazan crystals were solubilized with the addition of dimethyl sulfoxide (50 μL) and the absorbance was measured at 540 nm using a microplate reader (Multiscan Ascent). The cell death percentage was calculated with reference to the treated samples and the non-treated controls.

### 2.9. Apoptosis Analysis

#### Flow Cytometry

MSC 80 cells were cultured in 6-well plates at the density of 10^5^ cells per well, in 2 mL of complete medium. After overnight incubation, medium was replaced with a fresh medium containing MTSLs+PEG. The untreated cells were used as a control. After 24 h of treatment at 37°C or 5 h at 41°C, the cells were washed with PBS, digested with trypsin, and collected by centrifugation. They were then stained with FITC-labeled Annexin V and propidium iodide according to the manufacturer’s instructions^30^. These cells were finally detected with flow cytometry (Becton Dickinson, San Jose, CA, USA).

### 2.10. Cellular Uptake Studies

#### Raman microscopy

MSC 80 cells were incubated with 100 μg.mL^−1^ of MTSLs+PEG for 24 h. Then they were fixed for 15 min (4% paraformaldehyde, pH = 7.4) after being washed twice with PBS. Then, the samples were washed three times with distilled water and air-dried for Raman mapping (on XploRA PLUS Confocal Raman Microscope, Horiba Instruments, Japan). The excitation laser wavelength was 638 nm with 2 mW power at the sample surface (10% filtered, 600 g.mm^−1^ grating, 100× air objective, 200 µm slit, 300 µm hole). Spectra were recorded between 200 cm^−1^ and 3,000 cm^−1^, with an acquisition time of 2 s for point-by-point mapping (step size of 0.75 µm × 0.75 µm). The Raman map was analyzed by using classical least squares (CLS) fitting.

#### Confocal Microscopy

Cellular internalization of MTSLs+PEG was evaluated by confocal fluorescence microscopy. MSC 80 cells were incubated with NBD-PA-labelled MTSLs+PEG at a concentration of 100 µg.mL^−1^ for 24 h. After incubation, the cells were washed three times with PBS to remove unbound liposomes and fixed with 4% paraformaldehyde. Cell nuclei were stained with DAPI, and fluorescence images were acquired using a confocal microscope (ZEISS LSM 880 Fast Airyscan).

### 2.11. Cellular Stress and Heat Shock Proteins

RNA extraction and RTqPCR protocols used as described in Sundaram *et al*.^31^. Total RNA Isolation: Briefly, total RNA was extracted from each sample using 500μl of TRIzol reagent (Ambion Life Technologies 15596018) on ice. RNA precipitation was carried out in 100% Ethanol with glycogen overnight at −20°C. The next day the RNA was pelleted by centrifugation and washed three times with 70% cold ethanol. Once dried the samples were resuspended in 20μl RNA resuspension buffer containing 0.1 mM EDTA, pH 8. RNA. RNA quantity was assessed by Nanodrop then the samples were stored at −80°C till RTqPCR.

#### RTqPCR

Reverse transcription of 250 ng total RNA was carried out using Random Primers (Promega C1181) and MMLV Reverse Transcriptase (Sigma M1302) based on manufacturer’s instructions. Quantitative Real-Time PCR (qPCR) reactions were performed in 384-well plates with a final volume of 7μl/well, each well containing 300 nM gene-specific primers, 3.5 ng of sample cDNA, and 1X SYBR Green Master Mix (Absolute QPCR Mix, SYBR GREEN, ROX, Thermo Fisher AB1162B). Triplicates were performed for each reaction. The qPCR experiments were carried out on BioRad CFX384, including a No-Template-Control (NTC) to monitor for primer dimers and a No-RT-Control (NRT) to detect any genomic DNA contamination.

#### Reference genes and data analysis

*Tbp* and *Ppia* emerged as the most stable reference genes across the conditions of this study. The normalization factor was calculated as the mean Cycle Quantification (Cq) value of Tbp and Ppia for each sample. The relative expression of target genes was quantified employing the 2−ΔΔCt method^32^. The data was presented using Prism v8.0.

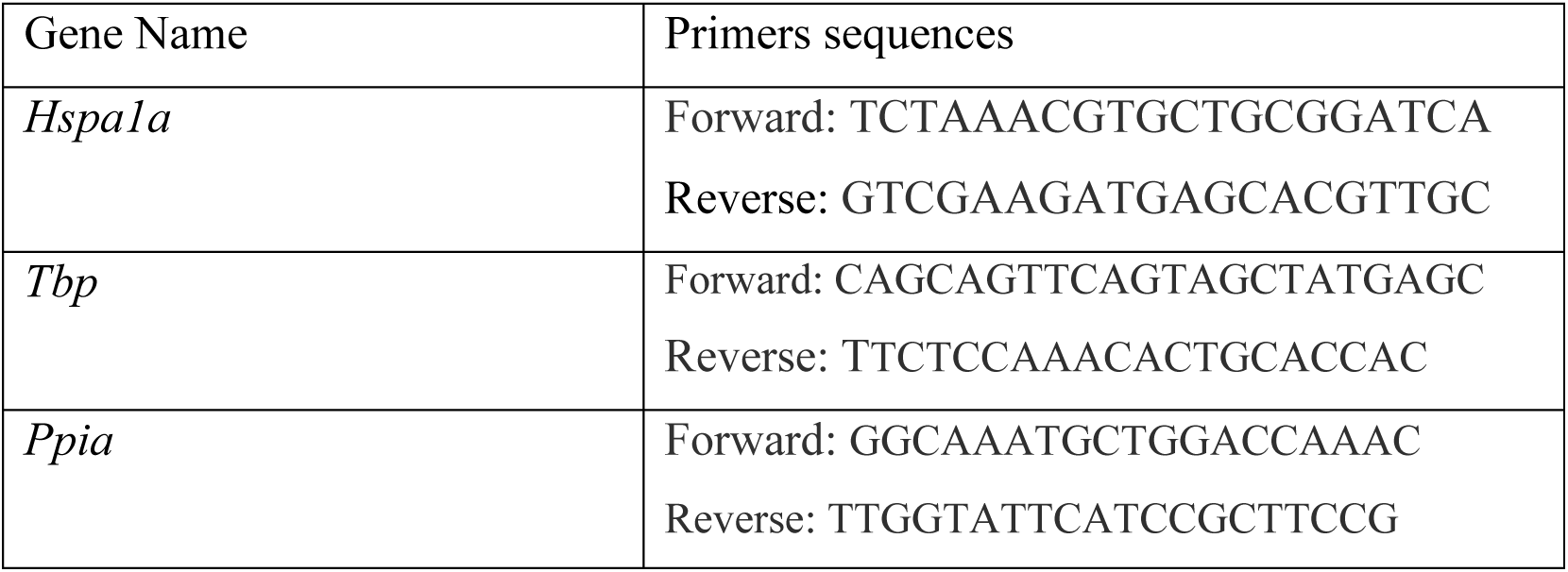

#### Western Blot

MSC 80 cells (1 × 10^6^ cells/well) were seeded in 6-well plates and cultured for 24 h in DMEM supplemented with GlutaMAX, 10% fetal bovine serum (FBS), and 1× Antibiotic-Antimycotic solution. Then, the medium was replaced with 2 mL of another one containing 100 μg.mL^−1^ of MTSL+PEG for 5 h at 41°C; cells were washed three times with PBS, harvested with a scraper after adding 100 µL of RIPA lysis solution with protease inhibitors, and centrifuged at 12,000 g for 20 min at 4°C. Equal amounts (20 μg) of proteins were separated on 10% SDS-PAGE gels and transferred to nitrocellulose membranes. These were blocked with 5% BSA in TBST (TBS; 0.1% Tween 20) at room temperature. Primary antibodies: mouse monoclonal to Hsp70 (5A5, Abcam) was used at 1:1000 dilution, rabbit polyclonal to beta actin (ab8227, Abcam) at 1:5000 dilution; secondary antibodies: goat anti-rabbit IgG Dylight 800 and anti-mouse IgG Dylight 680 at 1:10,000 each, (Thermo Scientific). Membranes were scanned an Odyssey infrared imaging device (Li-COR) and signals were quantified with Odyssey Application Software version 3.0 (Li-COR).

#### Immunocytochemistry

Cells were rinsed twice in PBS, fixed with 4% paraformaldehyde for 5 minutes, washed three times with PBS and permeabilized with 0.1% Triton in PBS for 20 min, then washed with PBS. The cells were blocked with buffer (2% Bovine Albumin Serum (BSA), 0.2% Tween-20) for 1 h at room temperature, then incubated with a primary antibody (Anti-hsp70 – ab2787 at 1:200) overnight at 4°C. The following day cells were washed, then incubated with the secondary antibody (Donkey anti-Mouse Cy3 - Jackson - 715-545-150 at 1:500) for 2 h at room temperature, washed, then stained with Hoechst. Cover slips were mounted after washing them three times with PBS. Images for morphological analysis were acquired with a ZEISS LSM710 confocal microscope.

### Statistical Data Analysis

Statistics are presented as standard deviation from the mean (n ≥ 3). The Student’s *t* test was performed using the Prism 3.0 version of GraphPad software (USA) to determine whether a difference between two groups was a significant factor. A minimum confidence level of 95% was considered significant (*** = P < 0.0001; ** = P < 0.01; * = P < 0.05; and NS indicates not statistically significant).

## 3. RESULTS AND DISCUSSION

### 3.1. Characterization of Magnetic Thermosensitive Liposomes

The magnetic nanoparticles were initially characterized before their incorporation into liposomal formulations. Transmission electron microscopy (TEM) revealed spherical nanoparticles with an average size of approximately 10.3 ± 1.5 nm (Figure S1). Electron diffraction analysis confirmed their crystalline magnetite structure, with diffraction reflections corresponding to the (200), (311), (400), (422), (511), and (440) crystallographic planes of magnetite (JCPDS 019-0629)^26^. Their hydrodynamic diameter (HD), measured by dynamic light scattering (DLS), was approximately 14 ± 5 nm, with a polydispersity index (PDI) of 0.210 ± 0.032. The thermosensitive liposomes (TSLs) were composed of DPPC and cholesterol (90/10 mol%), while the PEGylated formulation (TSLs+PEG) consisted of DPPC, cholesterol, and DSPE-PEG2000 (85/10/5 mol%). Fe_3-δ_O_4_ NPs were subsequently incorporated into the PEGylated liposomes using an extrusion process (Figure 1a), resulting in magnetic thermosensitive liposomes (MTSLs+PEG). Following preparation, the MTSLs+PEG were purified by centrifugation to remove unencapsulated nanoparticles. The iron content was determined, and the nanoparticle loading was estimated to be 250 μg of iron per 1,000 μg of lipids (Figure S2). Using the standard curve and protocol described in the Supplementary Materials, the encapsulation efficiency was determined to be 86%, indicating that the majority of the Fe_3-δ_O_4_ NPs were successfully encapsulated within the PEGylated liposomes.

**Figure 1:**
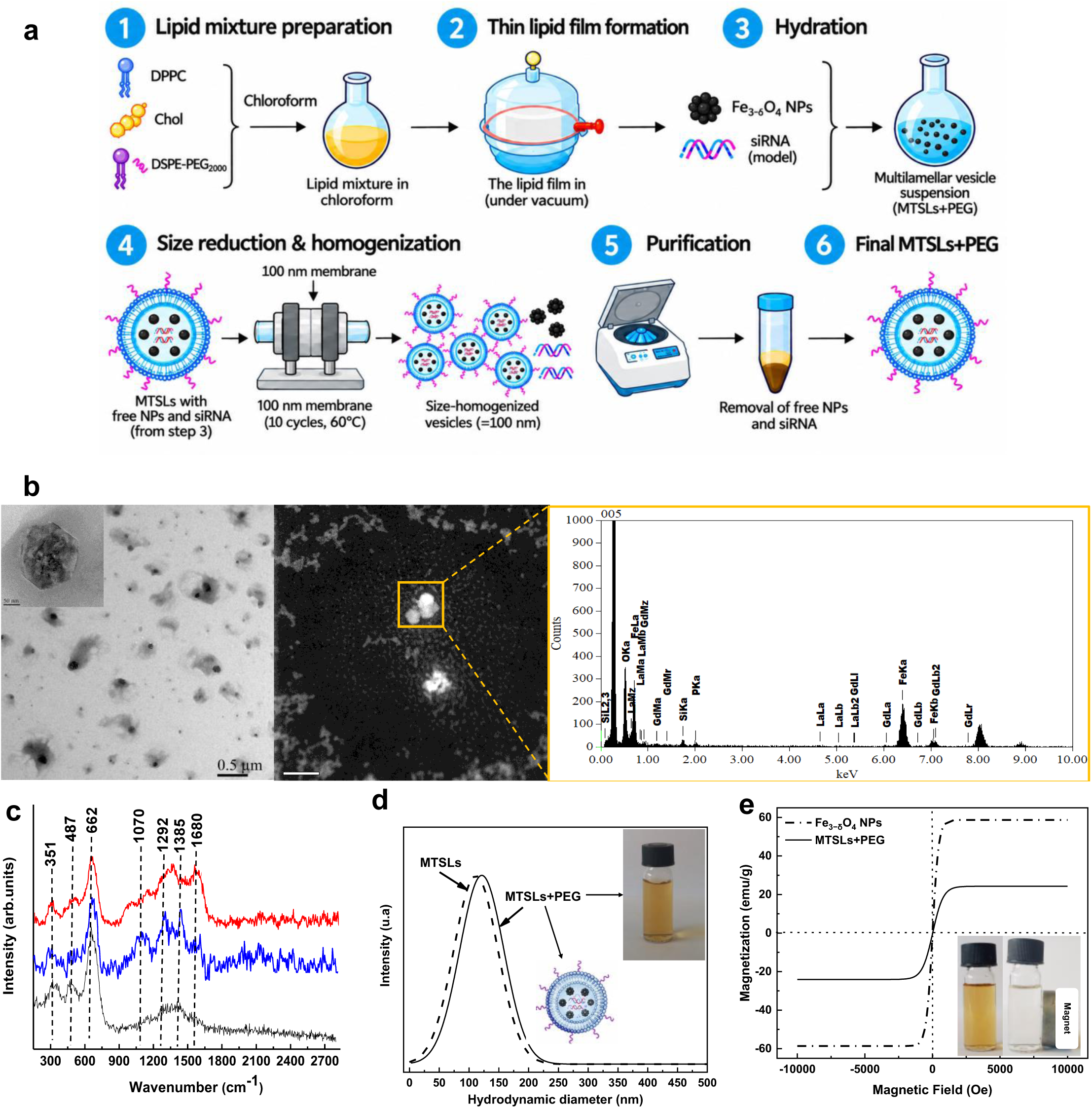
(a) Schematic representation of the preparation of MTSLs+PEG. (b) Bright-field TEM micrographs of MTSLs+PEG. The insets show a high-angle annular dark-field scanning transmission electron microscopy (HAADF-STEM) image of MTSLs+PEG and an energy-dispersive X-ray spectroscopy (EDS) spectrum confirming the presence of iron in the formulation. (c) Raman spectra of Fe_3-δ_O_4_ NPs (black), MTSLs (blue), and MTSLs+PEG (red). (d) Hydrodynamic size distributions of MTSLs and MTSLs+PEG in PBS, determined by DLS. (e) Magnetization curves of Fe_3-δ_O_4_ NPs and MTSLs+PEG dispersed in PBS, measured at 300 K.

The incorporation of Fe_3-δ_O_4_ NPs into the TSL+PEG was further investigated using complementary characterization techniques, including transmission electron microscopy, scanning transmission electron microscopy, energy-dispersive X-ray spectroscopy, and Raman spectroscopy^33^. STEM imaging clearly revealed electron-dense granules embedded within the TSLs+PEG structures (Figure 1b). Furthermore, the presence of a Fe peak in the EDS spectrum confirmed the incorporation of Fe_3-δ_O_4_ NPs into the liposomal formulation. STEM micrographs of the MTSLs+PEG showed a predominantly spherical morphology, with an average size of 101 ± 5 nm, as determined from TEM images.

Raman spectroscopy provided further evidence for the presence of Fe_3-δ_O_4_ NPs within the liposomal formulation (Figure 1c). The spectra of the Fe_3-δ_O_4_ NPs exhibited characteristic Raman bands in the 300–700 cm^−1^ region and at approximately 1,385 cm^−1^ ^34^. After incorporation of the Fe_3-δ_O_4_ NPs into the liposomes, these characteristic bands remained detectable, confirming the presence of the nanoparticles in the MTSL+PEG. In addition, new Raman bands were observed at approximately 1,070, 1,292, and 1,680 cm^−1^. The band at 1,070 cm^−1^ can be assigned to C–C stretching vibrations in the lipid components, whereas the band at 1,292 cm^−1^ can be attributed to CH₂ vibrations^35,36^. The band observed at approximately 1,680 cm^−1^ is characteristic of vibrations associated with cholesterol esters^37^. These results further support the successful incorporation of the Fe_3-δ_O_4_ NPs into the liposomal structure.

The size and size distribution of the different liposomal formulations were subsequently evaluated by DLS (Figure 1d and Table S1) and NTA (Figure S3). DLS measurements showed hydrodynamic diameters ranging from 108 ± 6 nm for TSLs to 117 ± 3 nm for MTSLs+PEG. Specifically, the mean diameters were 108 ± 6 nm for TSLs, 114 ± 4 nm for MTSLs, 115 ± 5 nm for TSLs+PEG, and 117 ± 3 nm for MTSLs+PEG. NTA measurements yielded particle sizes of approximately 98 ± 3 nm for MTSLs and 105 ± 2 nm for MTSLs+PEG. Overall, the TSLs and MTSLs exhibited slightly smaller hydrodynamic diameters than their PEGylated counterparts. This difference may be attributed to the presence of PEG chains at the liposome surface, which contribute to the hydrodynamic diameter measured by DLS^38^.

Differences in PDI were also observed between the formulations (Table S1). TSLs and MTSLs exhibited PDI values of 0.511 ± 0.014 and 0.621 ± 0.041, respectively, whereas TSLs+PEG and MTSLs+PEG showed lower PDI values of 0.211 ± 0.033 and 0.341 ± 0.021, respectively. A higher PDI indicates a broader distribution of particle sizes and may reflect greater heterogeneity within the samples^39^. Variations in liposome preparation, lipid composition, and experimental conditions can influence particle-size distribution^39^. In the present study, the lower PDI observed after PEG incorporation suggests that PEGylation may promote a more homogeneous particle-size distribution by reducing undesirable interactions and aggregation between liposomes^40,41^.

Differences in particle size obtained by DLS and NTA can be explained by the distinct measurement principles and experimental conditions associated with each technique. DLS determines particle size from fluctuations in scattered light caused by Brownian motion and provides a hydrodynamic diameter that includes the solvent layer associated with the particle. NTA tracks individual particles and determines their size from their Brownian motion, generally providing a more direct estimation of the particle diameter^42^. Therefore, differences between DLS and NTA measurements are expected and do not necessarily indicate changes in the physical structure of the nanovesicles.

The Zeta potential measurements also revealed differences between the formulations (Table S1). TSLs and MTSLs exhibited negative ZP values of −39 ± 6 mV and −42 ± 5 mV, respectively, whereas the PEGylated formulations showed values of −17 ± 3 mV for TSLs+PEG and −19 ± 2 mV for MTSLs+PEG. ZP reflects the electrostatic properties of the particle surface and is influenced by surface functional groups and interactions with the surrounding medium^43^. The negative ZP observed for liposomes and MTSLs is consistent with the presence of negatively charged components at the liposome surface, which may be associated with the lipid composition, including DPPC^44^. Following PEGylation, the shift toward less negative ZP values can be attributed to the presence of the PEG layer, which partially shields the surface charges and modifies the interfacial properties of the nanovesicles^45^.

Finally, the magnetic properties of the Fe_3-δ_O_4_ NPs and MTSLs+PEG were investigated by magnetization measurements at 300 K (Figure 1e). The magnetization curves exhibited negligible coercivity and remanence, confirming the superparamagnetic behavior of the Fe_3-δ_O_4_ NPs and demonstrating that this property was retained after their incorporation into the liposomal formulation (Figure 1e). The saturation magnetization was estimated to be 60 emu·g^−1^ for the Fe_3-δ_O_4_ NPs and 24 emu.g^−1^ for the MTSLs+PEG at 300 K (Figure 1e). The reduction in saturation magnetization after encapsulation can be attributed primarily to the dilution of the magnetic material within the diamagnetic liposomal matrix and to the reduced magnetic interactions between the nanoparticles^24^. Despite this decrease in saturation magnetization, all MTSLs+PEG samples exhibited a rapid and strong response to an external magnetic field, as illustrated in the inset of Figure 1e, confirming that their magnetic responsiveness was preserved after encapsulation.

### 3.2. 60-day stability of MTSLs+PEG in PBS at 4°C

In order to assess the stability of MTSLs+PEG under storage conditions, their physicochemical stability was evaluated by monitoring the HD, PDI, and ZP in PBS at 4 °C over a period of 60 days. No substantial changes in these parameters were observed during the storage period (data shown in the Supplementary Information (Figure S4)). The HD remained approximately 120 ± 5 nm, while the PDI and ZP remained around 0.321 ± 0.12 and −16 ± 3 mV, respectively, indicating that the nanovectors maintained relatively stable for up to 60 days in term of size, size distribution, and surface charge during at 4 °C.

The observed stability may be attributed to several factors. First, the presence of PEG at the liposome surface can provide steric stabilization, reducing close interactions between vesicles and thereby limiting aggregation and precipitation^46,47^. This steric effect may contribute to maintaining the size and colloidal stability of the MTSLs+PEG over time. In addition, storage at 4 °C may reduce lipid mobility and slow physicochemical processes that could otherwise contribute to liposome destabilization^48^.The lipid composition and the preparation process may also contribute to the overall long-term stability of the nanovectors^49^.

Although the PDI showed some variation during the 60-day storage period, values remained in the range of approximately 0.3-0.4, suggesting a moderate degree of polydispersity without a major change in the overall particle-size distribution. The maintenance of a relatively stable particle size and PDI over 60 days indicates that the MTSLs+PEG formulations did not undergo substantial aggregation or structural destabilization under the tested storage conditions. Overall, these results demonstrate that MTSLs+PEG maintained their main physicochemical characteristics during storage in PBS at 4 °C for at least 60 days.

### 3.3. Stability and surface charge of MTSLs+PEG in biological media at 37°C

To assess the stability of MTSLs+PEG under physiologically relevant conditions, their physicochemical properties were evaluated in cell culture media containing different concentrations of Fetal Bovin Serum (FBS) at 37 °C. The HD, PDI, and ZP were monitored in DMEM containing 0%, 10%, and 50% FBS over a period of 72 h. As shown in Figure 2, MTSLs+PEG maintained a relatively stable size and surface charge in DMEM at pH 7.1. After 72 h, the HD was approximately 142 ± 7 nm, with a PDI of 0.322 ± 0.010 and a ZP of −17 ± 4 mV, indicating that the nanovectors remained physically stable under serum-free conditions.

**Figure 2.**
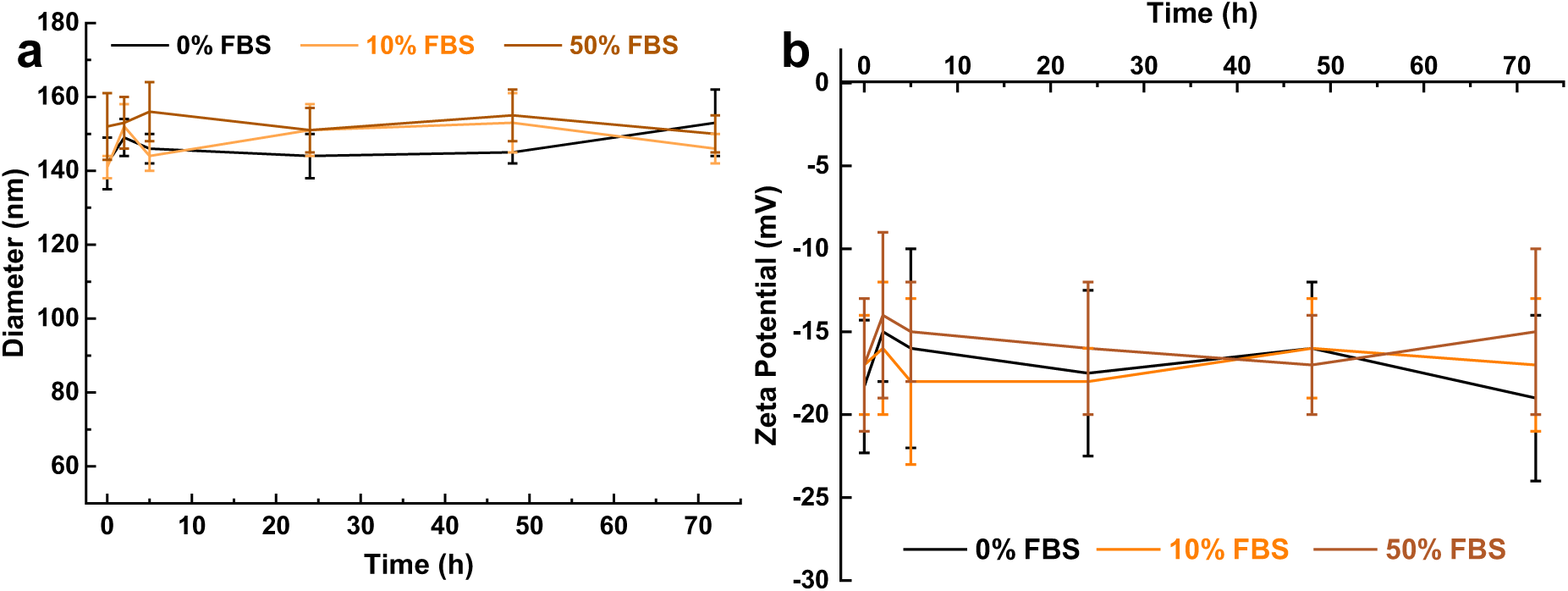
Stability study of MTSL+PEG in biological media. (a) Hydrodynamic diameter and (b) zeta potential of MTSLs+PEG after homogenization with DMEM containing different percentages of FBS: 0%, 10%, and 50% at 37°C.

The addition of FBS resulted in a moderate increase in particle size and PDI compared with DMEM alone, but no major changes in the overall physicochemical properties of MTSLs+PEG were observed over the 72h incubation period. In the presence of 10% FBS, the HDs were approximately 148 ± 6 nm and 150 ± 7 nm, with PDI values of 0.401 ± 0.083 and 0.422 ± 0.035, respectively. In 50% FBS, the corresponding HDs were approximately 149 ± 8 nm and 151 ± 5 nm, with PDI values of 0.445 ± 0.069 and 0.399 ± 0.098, respectively. The slight increase in HD and PDI in serum-containing media may be related to the interaction of serum proteins with the liposome surface and the possible formation of a protein corona.

The ZP values remained relatively stable in the presence of serum. After 72 h of incubation with 10% FBS, ZP values were approximately −16 ± 5 mV and −18 ± 4 mV, whereas values of approximately −18 ± 6 mV and −17 ± 5 mV were measured in the presence of 50% FBS (Figure 3b). The limited variation in ZP suggests that the surface charge of the MTSLs+PEG was largely preserved in protein-containing media.

**Figure 3.**
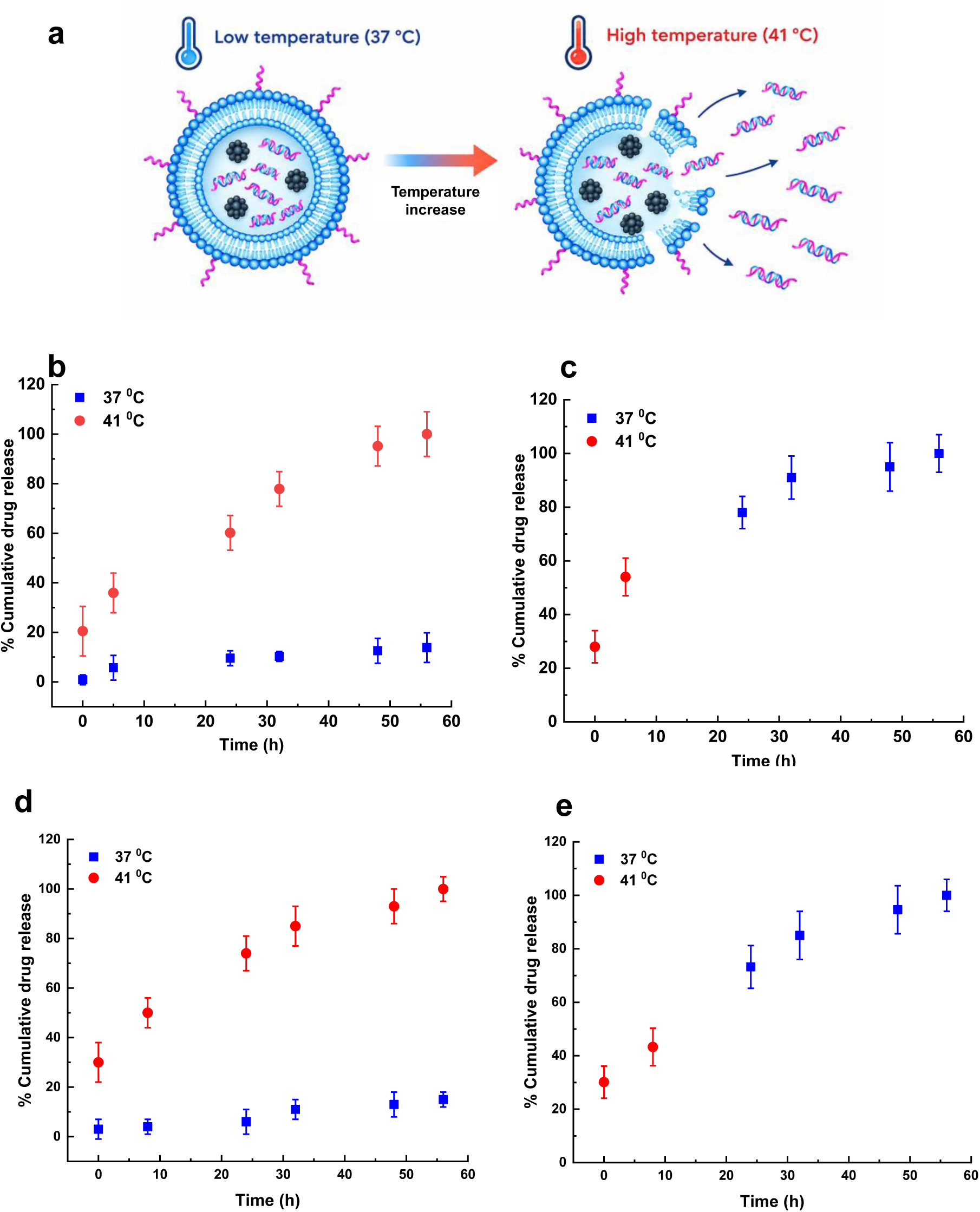
(a) Schematic illustration of temperature-responsive siRNA release from MTSLs+PEG. siRNA release profiles from MTSLs+PEG in (b, c) PBS and (d, e) DMEM supplemented with 50% FBS.

The stability of MTSLs+PEG in protein-rich environments may be attributed, at least in part, to the presence of PEG at the liposome surface. PEG can provide steric stabilization by creating a hydrated polymeric layer that limits close contact between vesicles and reduces nonspecific interactions with surrounding components^45,50^. In addition, the steric repulsion associated with the PEG layer can reduce particle–particle interactions and thereby limit aggregation^50^. These effects may contribute to the preservation of the size and surface properties of MTSLs+PEG in serum-containing media. Overall, the relatively limited changes in HD, PDI, and ZP over 72 h indicate that MTSLs+PEG maintain their main physicochemical characteristics under the tested biological conditions at 37 °C.

### 3.4. siRNA Release Profile as Function of Temperature and Time

Prior to investigating the siRNA release profile, it is important to briefly recall how the siRNA was incorporated into the MTSLs+PEG. As described in Section 2.3, siRNA was co-encapsulated with Fe_3-δ_O_4_ NPs during liposome preparation. Briefly, the lipid film composed of DPPC/Chol/DSPE-PEG2000 was hydrated with a suspension containing Fe_3-δ_O_4_ Nanoparticles and siRNA. The resulting suspension was subsequently extruded through a 100 nm polycarbonate membrane at 60 °C and purified to remove unencapsulated siRNA and nanoparticles. The resulting siRNA-loaded MTSLs+PEG were then stored at 4 °C until further experiments.

A fluorescently-labeled siRNA was used as a model cargo to investigate the release properties of MTSLs+PEG. Their thermoresponsive behavior is based on the phase transition of the DPPC-containing lipid membrane. Upon reaching the transition temperature (≈ 41 °C), changes in membrane organization are expected to promote the release of the encapsulated siRNA (Figure 3a). Characterizing the release profile as a function of temperature and time is therefore important for evaluating the temperature responsiveness of the MTSLs+PEG system and its ability to provide controlled siRNA release.

To investigate the release behavior of this delivery system, three samples of siRNA-loaded MTSLs+PEG were incubated in DMEM with or without 50% FBS for 60 h under three temperature conditions: 37 °C, 41 °C, and 41 °C for 5 h followed by 37 °C for the remaining 55 h. To monitor siRNA release, samples were centrifuged and the amount of siRNA present in the supernatant was determined by measuring its absorbance. The experiment was performed in triplicate, and the resulting siRNA release profiles from MTSLs+PEG in DMEM with and without 50% FBS are presented in Figure 3.

After incubation at 37 °C for 60 h, the cumulative siRNA release from MTSLs+PEG remained low, reaching 10% ± 3% and 11% ± 2% in DMEM containing 0% and 50% FBS, respectively. These results indicate that most of the siRNA remained associated with the liposomal formulation under the tested physiological temperature conditions.

In contrast, incubation at 41 °C resulted in a progressive increase in siRNA release over time. An initial release of approximately 25% was observed, followed by a continuous increase in the cumulative release, which reached approximately 100% after 60 h in both DMEM and DMEM supplemented with 50% FBS. No significant difference in the release profile was observed between the two media, suggesting that the presence of 50% FBS did not markedly affect siRNA release under the tested conditions (Figure 3).

Interestingly, the temperature-switching condition, consisting of incubation at 41 °C for 5 h followed by 37 °C for 55 h, also resulted in approximately 100% cumulative siRNA release after 60 h. The release profile was comparable to that obtained for MTSLs+PEG maintained continuously at 41 °C for 60 h (Figure 3). This observation suggests that exposure to 41 °C initiates the release process, which continues after the temperature is subsequently reduced to 37 °C.

Overall, the results demonstrate a clear temperature-dependent siRNA release behavior from MTSLs+PEG. At 37 °C, siRNA release remained limited over 60 h, whereas incubation at 41 °C markedly increased siRNA release. Moreover, this behavior was maintained in the presence of 50% FBS, indicating that the release properties of MTSLs+PEG were not substantially altered under the tested protein-rich conditions. These findings support the potential of MTSLs+PEG as a thermoresponsive platform for controlled siRNA release.

To further investigate the siRNA release kinetics and the underlying release mechanism, the experimental release data were fitted using several mathematical models, including zero-order, first-order, Higuchi, and Korsmeyer–Peppas models^51,52,23^. The corresponding equations and fitting procedures are provided in the Supporting Information.

The different models were compared based on their coefficient of determination (R^2^), with the model exhibiting the highest R^2^ value considered to provide the best fit to the experimental data. The kinetic constants and R^2^ values obtained for each model are summarized in Table S 2. Among the models tested, the Korsmeyer–Peppas model provided the best fit to the experimental data under the conditions investigated. Furthermore, the calculated release exponent (n) was below 0.5 for all samples. According to the Korsmeyer–Peppas model, these values are consistent with a release mechanism predominantly governed by Fickian diffusion.

The drug loading efficiency (DLE) of the MTSLs+PEG reached approximately 72 wt%. This parameter was determined from the UV–visible absorption curves, with the corresponding data presented in Figure S5. The obtained DLE values were higher than those previously reported in the literature^51^. Overall, these results indicate that the MTSLs+PEG formulation enabled efficient incorporation of the siRNA while maintaining a temperature-dependent release profile.

### 3.5. *In Vitro* Cytotoxicity Assay of MTSLs+PEG

To assess the cytotoxicity of MTSLs+PEG on the mouse Schwann cell line 80 (MSC 80), we measured the viability of cells at different concentrations using the MTT assay. Each MTT assay was repeated three times at 24 h, 48 h, and 72 h intervals. The results demonstrated the influence of MTSLs+PEG concentration on the MSC cell viability (Figure 4a).

**Figure 4.**
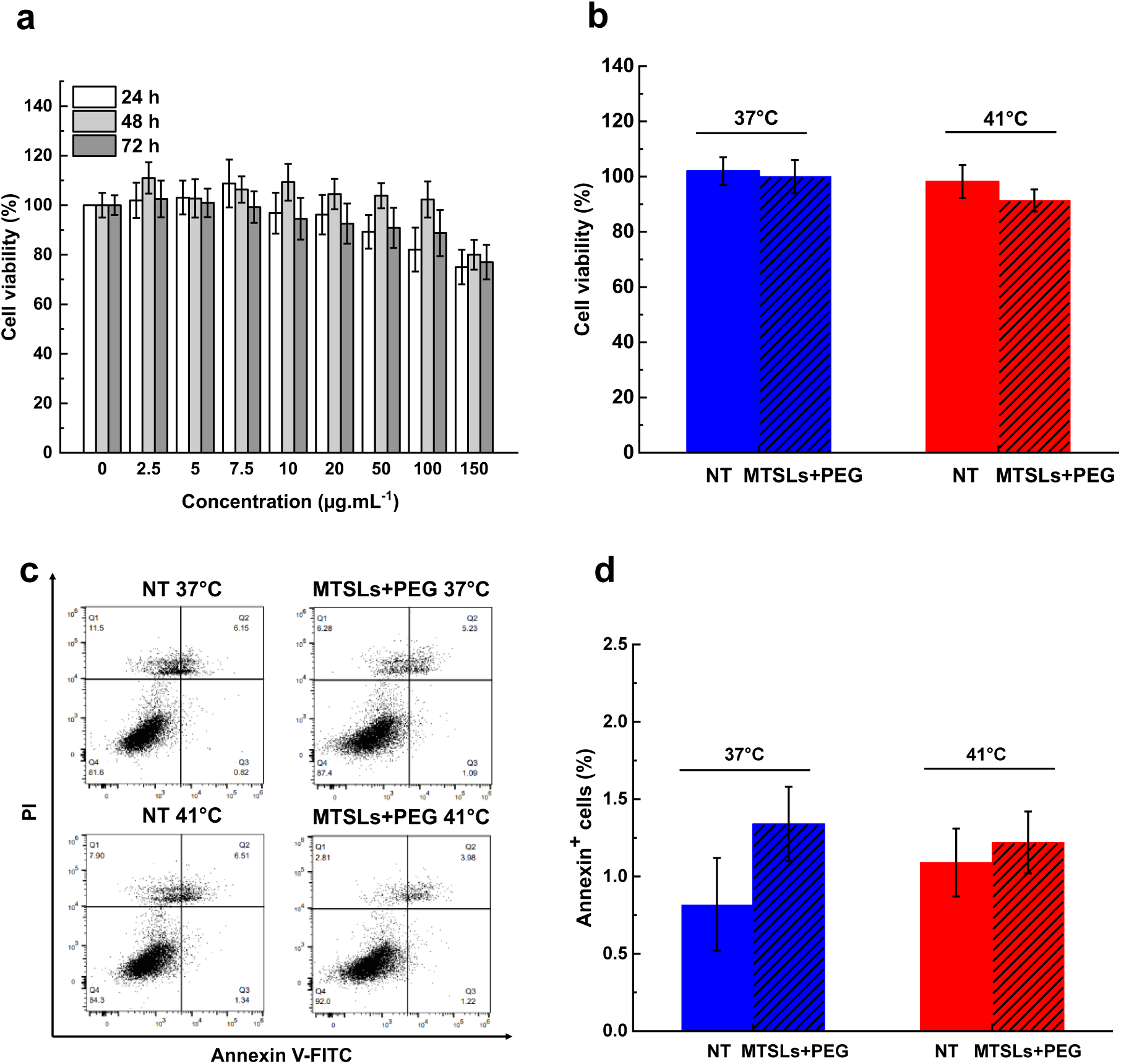
Cell viability assay of MSC 80 when treated with different concentrations of (a) MTSLs+PEG for 24, 48 and 72 h at 37°C and (b) MTSLs+PEG for 24 h at 37°C, and at 41°C for 5 h. (c) and (d) Cell apoptosis analysis of MSC 80 cells treated with MTSLs+PEG compared to controls at 37°C for 24 h or at 41°C for 5 h, by flow cytometry using Annexin V and PI staining. The data represent the mean of at least three independent experiments normalized to untreated controls. (NT: non-transfected cells).

Up to a MTSLs+PEG concentration of 100 µg.mL^−1^, we observed a gradual increase in cell viability over time. After 24 h of incubation, it was 94% ± 2%. This value gone up to 103% ± 4% after 48 h and reached 96% ± 3% after 72 h. These values indicate that exposure to MTSLs+PEG at 100 µg·mL^−1^ did not substantially reduce MSC 80 cell viability under the tested conditions. At higher concentrations, some variability in cell viability was observed. In particular, after 72 h of incubation, cell viability decreased to 84% ± 7.2% at 150 µg.mL^−1^. This reduction may indicate a concentration-dependent effect at higher MTSLs+PEG concentrations. MTSLs+PEG contain DPPC, cholesterol, DSPE-PEG_2000_, and Fe_3-δ_O_4_ NPs, and interactions between these components and the cells may contribute to the observed changes in viability^53^. These effects may depend on the concentration of the formulation, incubation time, and other experimental conditions^53^.

Overall, the results indicate that MTSLs+PEG were well tolerated by MSC 80 cells at concentrations up to 100 µg.mL^−1^, whereas a reduction in cell viability was observed at higher concentrations after prolonged incubation. Therefore, 100 µg.mL^−1^ was selected for subsequent experiments as a concentration that maintained cell viability under the conditions investigated.

We next evaluated whether the temperature used to trigger the thermoresponsive behavior of MTSLs+PEG affected cell viability. For the 41 °C experimental condition, MSC 80 cells were incubated with MTSLs+PEG at 41 °C for 5 h, followed by incubation at 37 °C for an additional 19 h. In the 37 °C group, cells were incubated with MTSLs+PEG at 37 °C for 24 h. As shown in Figure 4b, cell viability was 99% ± 2% and 97% ± 3% at 37 °C and 41 °C, respectively. No substantial reduction in cell viability was observed following the 5 h exposure to 41 °C in the presence of MTSLs+PEG. These results indicate that the thermal conditions used to activate the thermoresponsive formulation did not markedly affect MSC 80 cell viability under the conditions tested.

To further investigate whether exposure to 41 °C induced apoptotic cell death, MSC 80 cells were stained with Annexin V-FITC and propidium iodide (PI), followed by flow cytometry analysis (Figure 4c-d). The proportion of early apoptotic cells (Annexin V⁺/PI⁻) did not show a marked increase following treatment with MTSLs+PEG at 41 °C for 5 h. The corresponding early apoptosis percentages were 0.82%, 1.09%, 1.34%, and 1.22% for the respective control and MTSLs+PEG conditions at 37 °C and 41 °C (Figure 4d). These results indicate that neither MTSLs+PEG treatment nor the 5h exposure to 41 °C markedly increased early apoptosis under the experimental conditions used.

### 3.6. Cellular Uptake Efficiency of siRNA-Loaded MTSLs+PEG

Raman spectroscopy was used to investigate the cellular uptake of MTSLs+PEG^54,55^. MSC 80 cells were incubated with 100 µg.mL^−1^ MTSLs+PEG for 24 h at 37 °C, followed by washing and fixation. Raman mapping was then performed using the corresponding optical image as a reference (Figure 5a). As shown by the red region in the Raman map and the corresponding average spectrum (Figure 5b), characteristic Raman bands assigned to Fe_3-δ_O_4_ were detected at 278, 397, and 596 cm^−1^ within the cells^56^.

**Figure 5.**
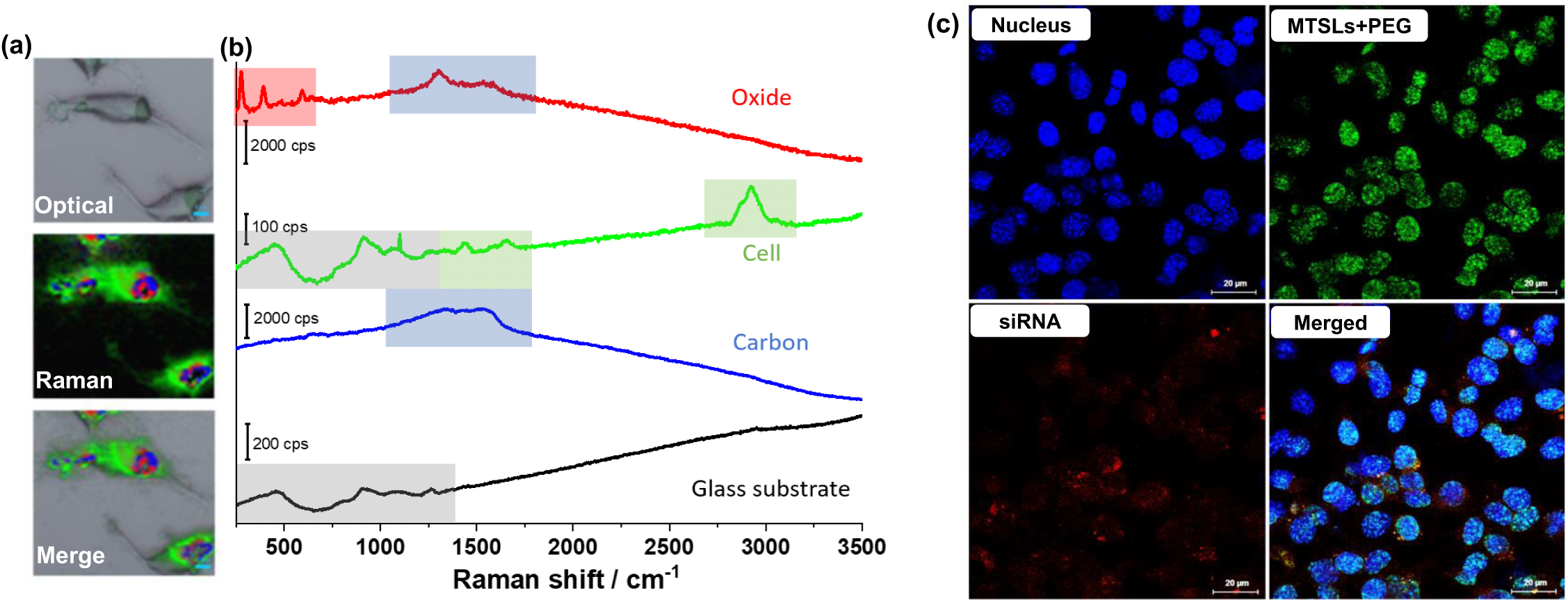
Raman imaging and spectral analysis of MSC 80 cells following MTSLs+PEG uptake. (a) Optical, Raman, and merged optical/Raman images of MSC 80 cells after incubation with MTSLs+PEG at a concentration of 100 µg.mL^−1^. (b) Average Raman spectra corresponding to the red, green, blue, and black regions identified in the Raman map. The peaks highlighted by red, blue, green, and grey boxes are attributed to iron oxide, carbon, cellular components, and the glass slide, respectively. (c) Confocal fluorescence microscopy images of MSC 80 cells incubated for 24 h with siRNA-loaded MTSLs+PEG at a concentration of 100 µg.mL^−1^.

In addition, broad bands in the 1310-1340 and 1530-1590 cm^−1^ ranges were observed. These signals may be associated with carbonaceous species generated by laser-induced photothermal modification of organic material at the iron oxide nanoparticle surface^57,58^. The corresponding signal was also detected in regions surrounding the Fe_3-δ_O_4_ -associated signal (blue region), suggesting local laser-induced modification of organic cellular material during Raman acquisition.

In the green regions of the Raman map (Figure 5a), the corresponding average spectrum (Figure 5b) displayed signals in the 1430-1650 cm⁻¹ and around 2920 cm⁻¹, which are consistent with cellular molecular components^59^. Signals observed between 200 and 1300 cm^−1^ were also detected in the sample-holder region, as indicated by comparison with the glass-slide spectrum (black region in Figure 6b). The detection of characteristic Fe_3-δ_O_4_ Raman bands within the cellular regions, combined with their absence from regions outside the cells, supports the presence of Fe_3-δ_O_4_ containing material within MSC 80 cells. However, Raman mapping alone does not establish whether intact MTSLs+PEG were internalized or whether the nanoparticles were released from the liposomes prior to or during cellular uptake.

**Figure 6.**
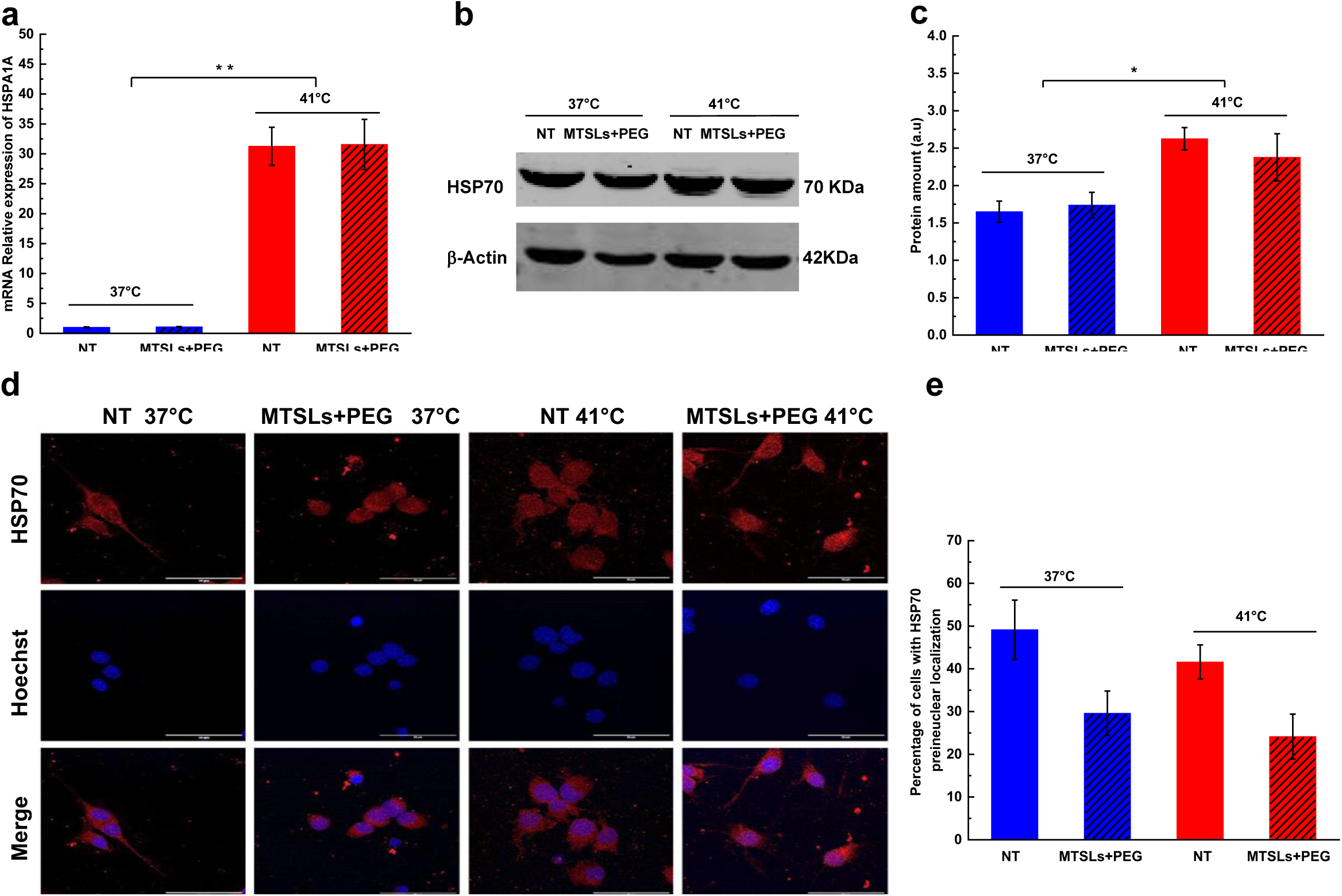
Biological impact of thermal stress on Hsp70 expression and localization in MSC 80 cells. (a) Relative Hspa1a mRNA expression measured by RT-qPCR. (b–c) Representative Western blot and relative quantification of Hsp70 protein expression. Data are expressed relative to the 37 °C control condition; p < 0.05, Mann-Whitney U test. (d) Representative immunofluorescence images showing Hsp70 localization. (e) Quantification of the percentage of cells displaying perinuclear Hsp70 localization. Cells were analyzed from different regions of interest and independent experiments. Scale bar: 10 μm. The data represent the mean of at least three independent experiments. (NT: non-transfected cells).

To evaluate the cellular internalization of siRNA-loaded MTSLs+PEG, the liposomes were labelled with NBD-PA to enable their visualization by confocal fluorescence microscopy. MSC 80 cells were incubated with the formulation, and their nuclei were stained with DAPI (Figure 5c). Confocal microscopy images revealed a green fluorescence signal associated with MTSLs+PEG, distributed throughout cell-associated regions surrounding the DAPI-stained nuclei. The merged images showed the presence of fluorescently labelled liposomes within these regions, suggesting cellular internalization of MTSLs+PEG after 24 h of incubation. A red fluorescence signal corresponding to the labelled siRNA was also detected in cell-associated regions, indicating the presence of siRNA in association with the cells.

The internalization of MTSLs+PEG may be influenced by several physicochemical properties of the formulation, including lipid composition, particle size, and surface charge. Cholesterol is an important component of biological membranes and can influence interactions between lipid-based nanoparticles and cellular membranes^58^. These interactions may contribute to cellular uptake through processes such as membrane fusion and/or endocytosis. In addition, particle size and surface charge can affect nanoparticle-cell interactions and cellular internalization^58^. The present results therefore support cellular uptake of the MTSLs+PEG formulation, although the specific internalization mechanism was not directly investigated in this study.

### 3.7. Quantification of Hsp70 proteins in MSC 80 cells after a thermal stress

As the MTSLs+PEG system is designed to respond to an increase in temperature around 41°C, we investigated whether the thermal stimulus used in our experiments could activate the cellular heat-shock response. Heat shock proteins are a family of chaperones, produced by cells under a stressful condition to prevent their aggregation or to disaggregate misfolded proteins in them^60,61^. We therefore evaluated the expression of Hsp70 following exposure of MSC 80 cells to 41°C, in the presence or absence of MTSLs+PEG.

To study the effect of MTSLs+PEG under thermal stress, we used two experimental conditions: cells maintained at 37°C for 5 h as the control condition and cells exposed to 100 µg of MTSLs+PEG at 41°C for 5 h. Hsp70 expression was evaluated using RT-qPCR, Western blotting, and immunofluorescence^62,63^.

We first evaluated the expression of *Hspa1a*, the gene encoding Hsp70, which plays a crucial role in the cellular response to stress and protein homeostasis. *Hspa1a* expression in MSC 80 cells was analyzed by RT-qPCR using sequence-specific primers. As illustrated in Figure 6a, *Hspa1a* mRNA was detected under all experimental conditions, with different relative expression levels. At 37°C, the relative mRNA expression of Hspa1a was similar in cells with or without MTSLs+PEG, with values of 1.09 ± 0.06 and 1.10 ± 0.04, respectively. At 41°C, *Hspa1a* mRNA expression increased to 31 ± 3% in the absence of MTSLs+PEG and 31 ± 4% in the presence of MTSLs+PEG. These results indicate that exposure to 41°C was associated with an increase in *Hspa1a* mRNA expression, whereas the presence of MTSLs+PEG did not produce an additional detectable effect under the conditions tested.

The protein expression of Hsp70 was then evaluated by Western blot analysis (Figure 6b-c). Cells exposed to MTSLs+PEG at 41°C for 5 h showed increased Hsp70 protein expression compared with the control condition maintained at 37°C. This observation is consistent with the activation of the heat-shock response following exposure to elevated temperature. Additionally, no additional increase in Hsp70 protein expression was observed that could be attributed specifically to the presence of MTSLs+PEG under the tested conditions (Figure 6c). Thus, the observed increase in Hsp70 expression appears to be primarily associated with the thermal stimulus rather than with the presence of MTSLs+PEG.

The difference between the magnitude of the mRNA and protein responses should be interpreted with caution, as mRNA and protein levels are regulated on different timescales. Therefore, without additional kinetic experiments, the present data do not allow us to attribute the difference specifically to the half-life of Hsp70 protein.

To further characterize the cellular response to thermal stress, we analyzed Hsp70 protein localization in MSC 80 cells by immunofluorescence. Hsp70 was predominantly detected in the cytoplasmic compartment under the conditions tested (**Figure** 6d-e). Rather than considering the number of cells analyzed as independent biological replicates, the percentage of cells displaying a perinuclear Hsp70 localization pattern was quantified across different regions of interest and independent experimental replicates. At 37°C, Hsp70 was predominantly detected in the cytoplasm in both control cells and cells treated with MTSLs+PEG. At 41°C, Hsp70 remained predominantly cytoplasmic, with a lower proportion of cells displaying the perinuclear localization pattern in the MTSLs+PEG condition. The percentages of cells displaying perinuclear Hsp70 localization were 48.2 ± 6.1% and 23.3 ± 5.4% for cells treated with MTSLs+PEG at 37°C and 41°C, respectively (Figure 6e).

Overall, the increase in Hspa1a mRNA and Hsp70 protein expression following exposure to 41°C indicates activation of the heat-shock response under the conditions investigated. However, the immunofluorescence data mainly describe the intracellular distribution of Hsp70 and do not by themselves establish a direct relationship between Hsp70 localization and PMP22 aggregation or CMT1A progression. Further experiments using a PMP22-targeting siRNA and appropriate CMT1A models would be required to determine whether modulation of the heat-shock response contributes to the handling of misfolded PMP22 proteins.

## 4. CONCLUSION

In this study, we developed and characterized a magnetic thermosensitive liposomal nanocarrier (MTSLs+PEG), designed as a proof-of-concept platform for delivering siRNA and controlled thermal stimulation in Schwann cells. The formulation was composed of DPPC, cholesterol, and DSPE-PEG2000 and incorporated magnetic iron oxide nanoparticles. Physicochemical characterization confirmed the formation of nanovectors with suitable colloidal properties and demonstrated their stability under the tested storage and biological conditions.

Using a fluorescent model siRNA, we demonstrated the ability of MTSLs+PEG to associate with and deliver siRNA-associated material to MSC 80 Schwann cells. The present study was designed to evaluate the delivery properties of the nanocarrier and did not aim to demonstrate a therapeutic effect of siRNA or a reduction in PMP22 expression. Therefore, these results constitute a proof of concept for siRNA delivery rather than evidence of PMP22 silencing or therapeutic efficacy in CMT1A.

The thermal response of the system was also investigated. Exposure of MSC-80 cells to 41°C was associated with an increase in Hspa1a mRNA and Hsp70 protein expression, indicating activation of the cellular heat-shock response under the tested conditions. The presence of MTSLs+PEG did not result in a clearly additional increase in Hsp70 expression compared with the thermal stimulus alone. Immunofluorescence analysis further showed that Hsp70 was predominantly localized in the cytoplasmic compartment, although the present data do not establish a direct relationship between Hsp70 localization and PMP22 aggregation.

Overall, these findings support the feasibility of using MTSLs+PEG as a multifunctional nanocarrier combining siRNA delivery with a thermally responsive component in Schwann cells.

## Acknowledgements

We are indebted to the IVeTh platform for providing access to the instruments, Florence Gazeau, Amanda Silva Brun and Cyrille Richard for their fruitful discussions on the characterizations, Charbel Massaad and Liliane Massade for discussions on the CMT. The protocol schematic was initially created using the free version of BioRender. AI tools were used solely to improve the visual quality of schematic illustrations. We thank the BioMedTech facilities platform (Université Paris Cité) for providing us with the equipment necessary for molecular and cellular biology experiments (Western Blot, qPCR, cell sorting).

