## Supplementary Information for "Magnetic Thermosensitive Liposomes as a Multifunctional Platform for the Controlled Delivery of siRNA to Schwann Cells"

Email: Sophie.bernard@u-pariscite.fr

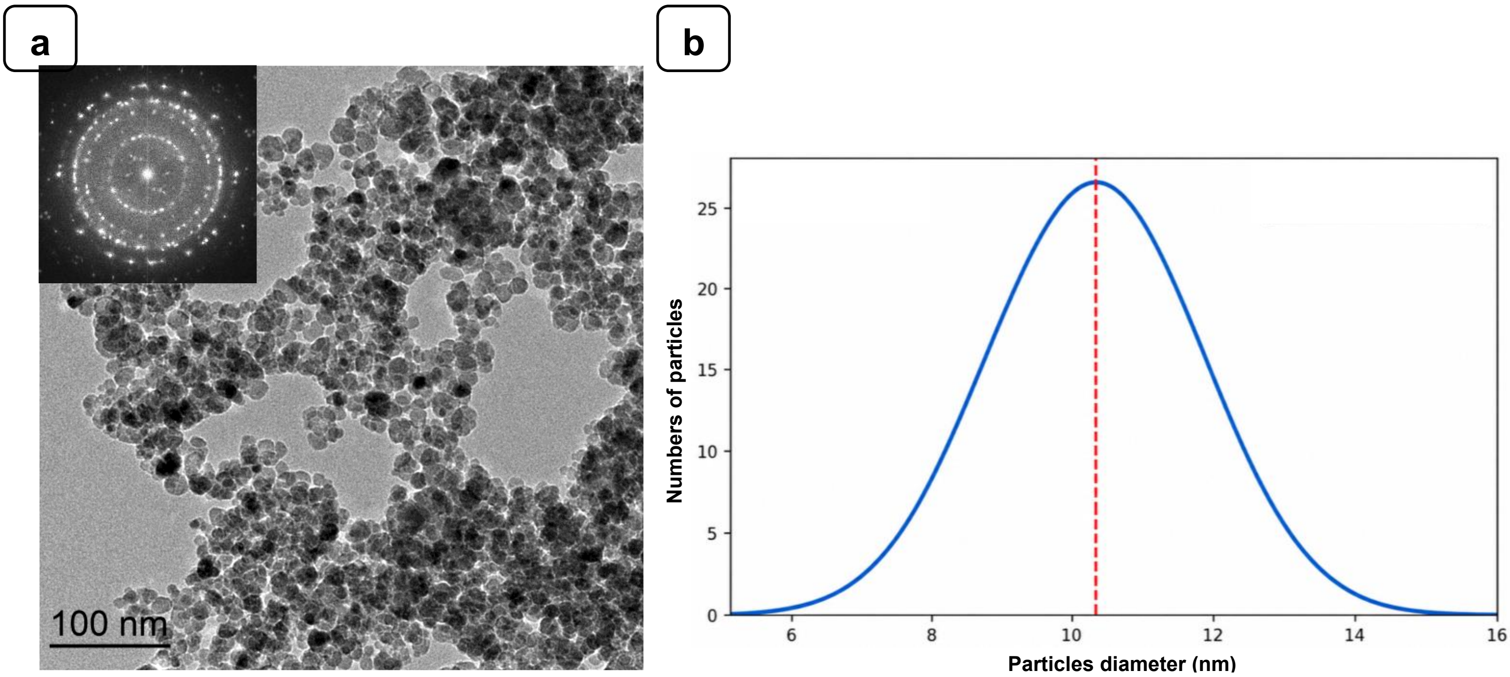


**Figure S1.** (a) Transmission electron microscopy (TEM) image of $Fe_{3-\delta}O_4$ NPs nanoparticles, with the corresponding selected-area electron diffraction pattern shown in the inset. (b) Particle size distribution of $Fe_{3-\delta}O_4$ NPs nanoparticles determined from TEM analysis.

**Quantification of Non Encapsulated Magnetic Nanoparticles:**

Liposomes loaded with superparamagnetic iron oxide nanoparticles were prepared using the extrusion method, with an initial amount of 250 µg of iron oxide nanoparticles and 1 mg of lipids. Following extrusion, the liposomal suspension was purified by centrifugation to separate non-encapsulated iron oxide nanoparticles from the liposomes. The fraction containing non-encapsulated nanoparticles was collected and analyzed by UV–Vis spectrophotometry to determine their concentration. The absorbance of iron oxide nanoparticles was measured at 360 nm, and their concentration was calculated using the calibration curve shown in Figure S2.

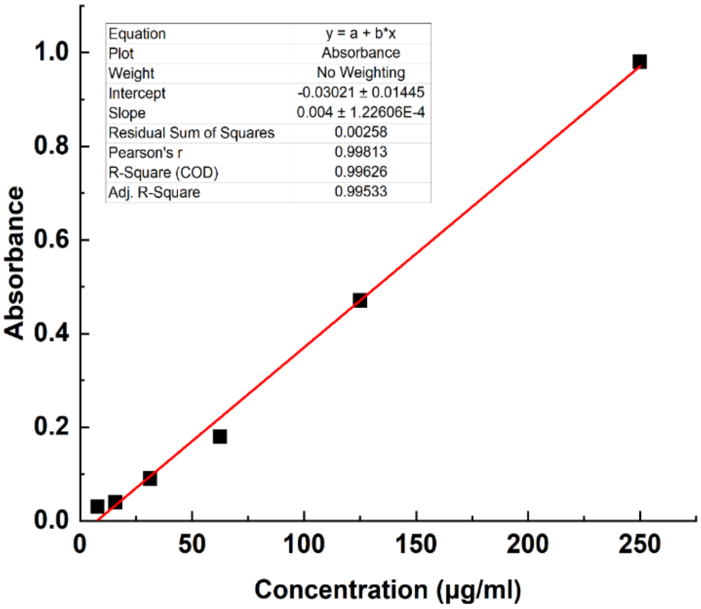


**Figure S2.** Calibration curve of iron oxide nanoparticles.

The results indicated an apparent encapsulation efficiency of 86% for the iron oxide nanoparticles. The centrifugation-based purification process was designed to remove non-encapsulated nanoparticles while minimizing liposome loss. However, nanoparticles adsorbed onto the outer surface of the liposomes may also have been removed during purification. Assuming negligible liposome loss and efficient separation of non-encapsulated nanoparticles, the fraction of nanoparticles not recovered during purification was considered to be associated with the liposomal formulation. Overall, these findings suggest that the preparation method enables efficient incorporation of iron oxide nanoparticles into the liposomal formulation.

**Table S1**. Hydrondynamic diameter, zeta potential and PDI of $Fe_{3-\delta}O_4$ NPs, TSLs, MTSLs, TSLs+PEG and MTSLs+PEG dispersed in PBS (at room temperature) determined by DLS. The results are given as average of three independent measurements ± standard deviation.

| | TSLs | TSLs+PEG | MTSLs | MTSLs+PEG |
|---|---|---|---|---|
| **HD (d.nm)** | 108 ± 6 | 115 ± 5 | 114 ± 4 | 117 ± 3 |
| **Zeta Potential (mV)** | -39 ± 6 | -17 ± 3 | -42 ± 5 | -19 ± 2 |
| **PDI** | 0.511 ± 0.014 | 0.211 ± 0.033 | 0.621 ± 0.041 | 0.341 ± 0.021 |

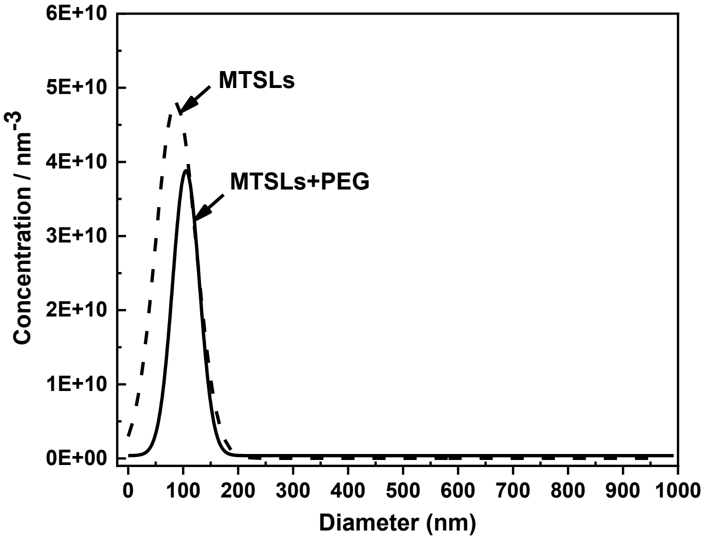


**Figure S3:** Hydrodynamic size distributions of MTSLs and MTSLs+PEG in PBS, determined by NTA.

### Stability and Surface Charge of Magnetoliposomes in Biological Media

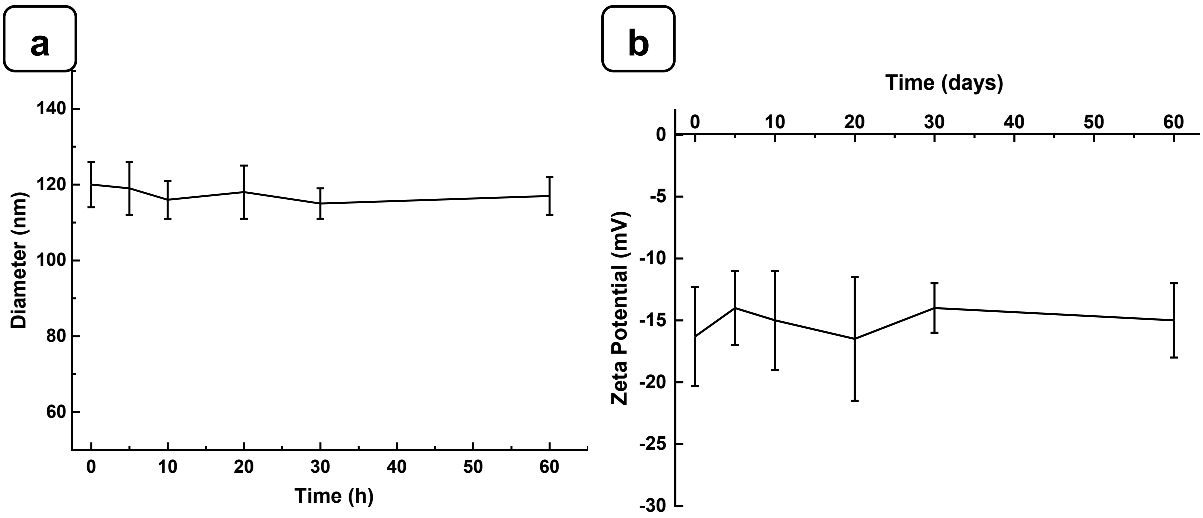


**Figure S4.** (a) Hydrodynamic diameter, and **(**b) zeta potential of MTSLs+PEG in PBS at 4°C during 60 days.

### siRNA Release Profile as Function of Temperature and Time in Physiological Media

The zero-order reaction is concentration-independent and expressed as:

$$M_t = M_0 + K_0.t \qquad (1),$$

where $M_t$ is the concentration of a drug released at time t, $M_0$ is the initial concentration of the drug, $K_0$ is the kinetic constant.

The first-order reaction is expressed as:

$$M_t = M_\infty (1 - \exp [-K_1.t ]) \quad (2),$$

where $K_1$ is the kinetic constant.

Higushi’s model describes a drug release from a solid system as:

$$M_t = K_h. \sqrt{t} \qquad (3),$$

where $K_h$ is the kinetic constant.

Korsmeyer–Peppas model details a drug release from a polymeric matrix and expressed as:

$$\frac{Mt}{M\infty} = K_k .t^n \qquad (4),$$

where $K_k$ is the kinetic constant and n is the release exponent. If $n \leq 0.5$, the model obeys the Fickian diffusion and if $0.5 < n < 1$, it is non-Fickian.

**Table S2.** siRNA release kinetics data from MTSLs+PEG, before and after contact with 50% FBS at 72 h.

| | | Zero Order | | First Order | | Higushi | | Korsmeyer–Peppas | | |
|---|---|---|---|---|---|---|---|---|---|---|
| Samples | T (°C) | $K_0$ | $R^2$ | $K_1$ | $R^2$ | $K_h$ | $R^2$ | $K_{kp}$ | $R^2$ | n |
| MTSLs+PEG (0% FBS) | 37 | 0.158 | 0.735 | 0.026 | 0.591 | 1.383 | 0.919 | 0.021 | 0.933 | 0.466 |
| MTSLs+PEG (0% FBS) | 41 | 1.288 | 0.958 | 0.023 | 0.831 | 10.249 | 0.992 | 0.220 | 0.996 | 0.362 |
| MTSLs+PEG (50% FBS) | 37 | 0.209 | 0.919 | 0.039 | 0.670 | 1.700 | 0.970 | 0.010 | 0.990 | 0.470 |
| MTSLs+PEG (50% FBS) | 41 | 1.310 | 0.960 | 0.024 | 0.830 | 10 .370 | 0.980 | 0.200 | 0.991 | 0.380 |

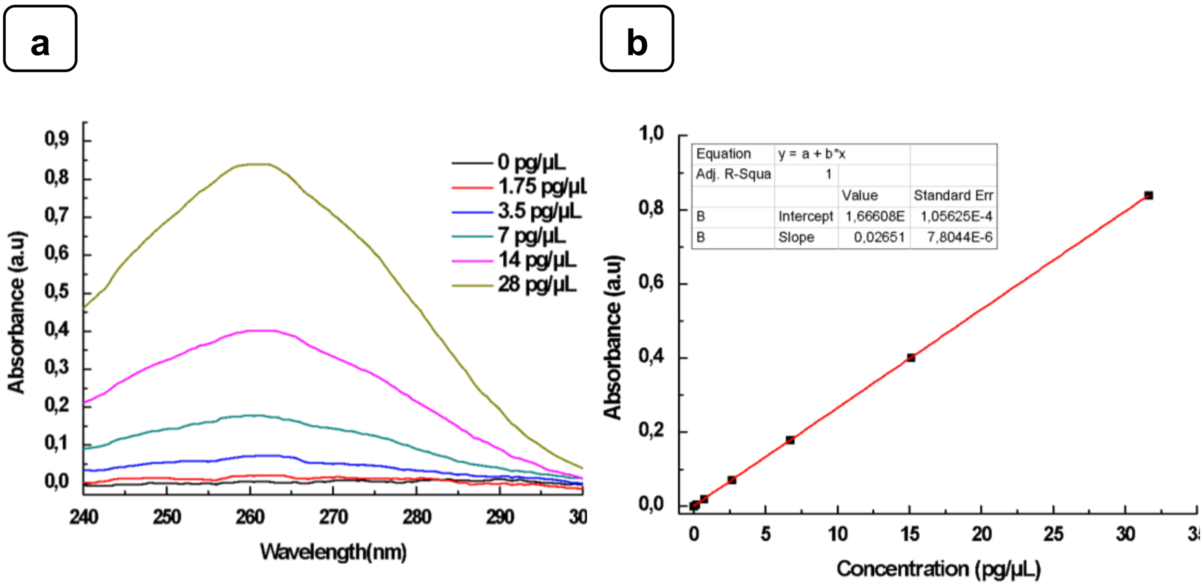


**Figure S5.** Absorbances of different siRNA concentration solutions and Calibration curve of siRNA.
